# A senescence-associated stress state across human brain cell types tracks Alzheimer’s pathology, cognition, and lipid peroxidation

**DOI:** 10.64898/2026.12.02.770887

**Authors:** Boyang Li, Jaroslav Bendl, Tereza Clarence, Donghoon Lee, Shaowei Wang, Yi Zhu, Xiaohui Yu, Anastasiia Sadybekov, Stan Louie, Vsevolod Katritch, Chang Shu, Panos Roussos, Hussein Yassine

## Abstract

Cellular senescence is linked to Alzheimer’s disease (AD), but how senescence across brain cell types relates to disease in people remains poorly understood. Here, we built SenAD, a model that integrates senescence-related gene expression across brain cell subtypes, using single-nucleus transcriptomes from 1,311 individuals in three cohorts. SenAD outperformed existing senescence signatures in distinguishing AD from cognitively normal aging, tracked amyloid, tau, and cognitive decline, and extended to early AD, non-AD dementia, bulk and spatial transcriptomes, and mouse models. Excitatory neurons, microglia, and vascular cells contributed most, converging on oxidative stress and MAPK signaling. In matched brain lipidomes, higher SenAD scores were associated with lower arachidonic acid-containing phospholipids and higher lipid peroxidation products. Inhibiting cytosolic phospholipase A2 (cPLA2) in AD mice reduced SenAD scores, lipid peroxidation, and MAPK activation. Together, this study defines a senescence-associated stress state in the human brain that tracks dementia and links it to lipid peroxidation.

**Graphic Abstract:** 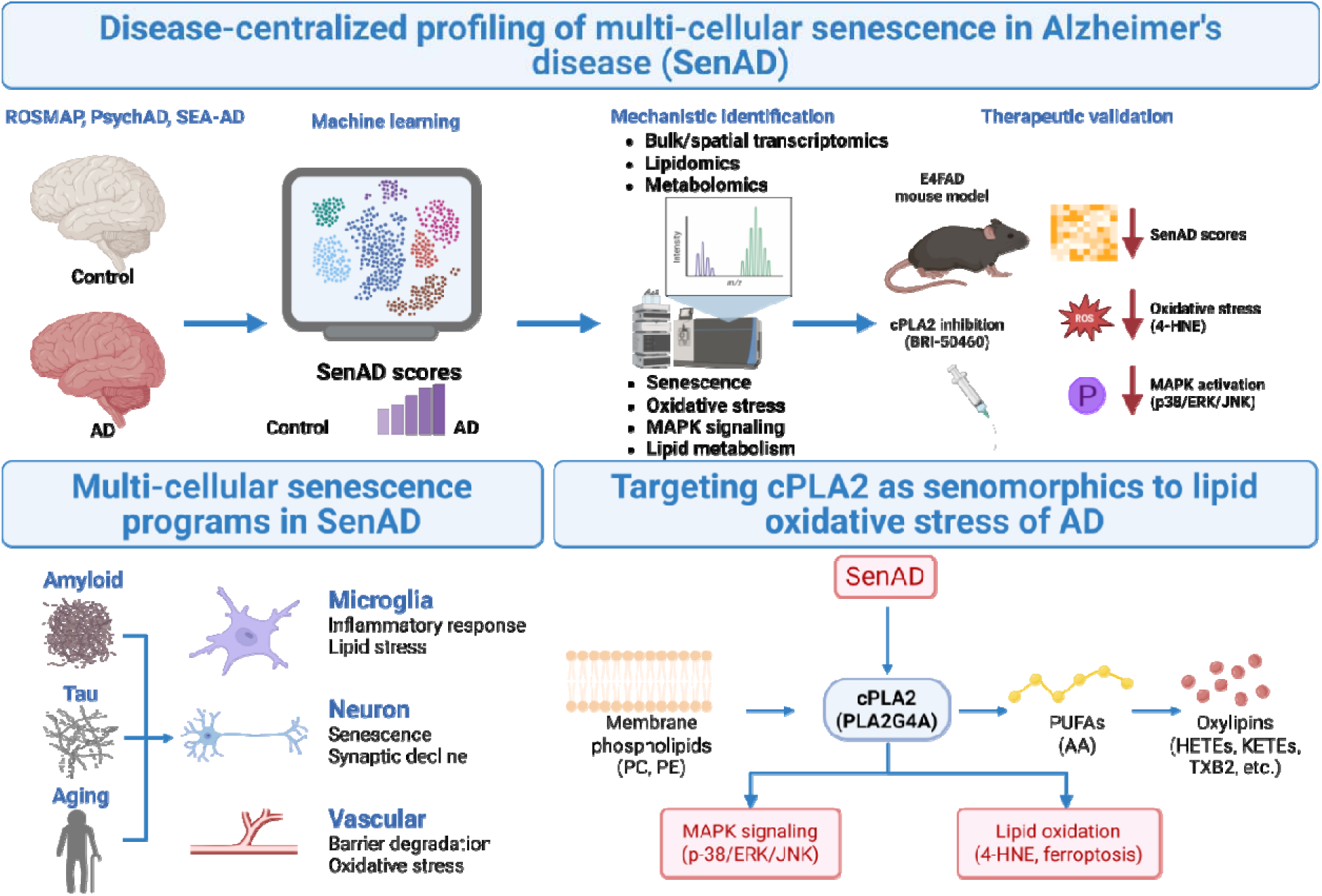

**In brief:** Li et al. build SenAD, a model that combines senescence-related gene expression across human brain cell types. SenAD tracks Alzheimer’s pathology and cognition, links neuronal, microglial, and vascular stress to phospholipid remodeling, and nominates cPLA2, whose inhibition lowers the SenAD signal and lipid peroxidation in AD mice.

**Highlights:**

- SenAD combines senescence-related gene expression across human brain cell types
- SenAD tracks amyloid, tau, and cognition across cohorts, platforms, and species
- Neuronal, microglial, and vascular stress converges on phospholipid remodeling
- cPLA2 inhibition lowers SenAD, lipid peroxidation, and MAPK activation in AD mouse models

## Introduction

Alzheimer’s disease (AD) develops over decades in the aging brain, and age is its strongest risk factor. Cellular senescence, a stress response in which cells stop dividing, resist death, and secrete inflammatory and tissue-remodeling factors, is a hallmark of aging and has been implicated in AD ^1–4^. Clearing senescent cells reduces tau and amyloid pathology in mouse models ^5, 6^, and senolytic drugs have entered early clinical testing in AD ^7^. In the human brain, senescence-like states have been described in excitatory neurons bearing tau tangles ^8^, in microglia ^9^, and in cells of the blood–brain barrier ^10^, as well as in astrocytes and oligodendrocyte lineage cells ^4, 11^. The NIH SenNet atlas has shown that senescent cells take many forms, or senotypes, depending on cell type and tissue ^12^, and senescence-related programs in the brain differ between neurons and glia ^13, 14^.

This diversity creates a measurement problem. Current senescence tools, including SenMayo, SenCID, DeepScence, and SenePy, ask whether an individual cell or sample appears senescent ^2, 14–16^. In the AD brain, however, canonical senescence markers rise in some cell types and fall in others, so cell-level scores and their averages give a weak and inconsistent disease signal. What matters for an individual may be the combined pattern of senescence-related changes across all brain cell types, rather than the abundance of senescent cells of any single type. Whether such a person-level senescence state exists, whether it tracks amyloid, tau, and cognitive decline, and which biological processes it reflects remain unknown. These questions can now be addressed because single-nucleus transcriptomes are available for more than a thousand human brains with detailed neuropathological and cognitive data ^17–19^. The answer also matters for treatment. If senescence in AD is a distributed stress state, drugs that modify that state (senomorphics) may be more practical than drugs that remove senescent cells, but testing them requires a readout of the state itself.

Here, we developed SenAD, a machine learning model that integrates senescence-related gene expression across high-resolution brain cell subtypes into a single score for each individual. Using 1,311 human single-nucleus transcriptomes from the ROSMAP, PsychAD, and SEA-AD cohorts, we trained SenAD and validated it in an independent cohort, in bulk and spatial transcriptomes, and in AD mouse models. SenAD outperformed existing senescence signatures in distinguishing AD from cognitively normal aging, tracked amyloid, tau, and cognitive decline, and extended to early AD and non-AD dementia. Its most informative features came from excitatory neurons, microglia, and vascular cells and converged on oxidative stress, MAPK, and p53 signaling. Matched human brain lipidomics linked higher SenAD scores to lower arachidonic acid-containing phospholipids and higher lipid peroxidation products. These findings pointed to cytosolic phospholipase A2 (cPLA2, encoded by PLA2G4A), which releases arachidonic acid from membrane phospholipids and is activated by MAPK ^20, 21^. PLA2G4A was enriched in the cell types that drove SenAD, and pharmacological inhibition of brain cPLA2 lowered SenAD scores, lipid peroxidation, and MAPK activation in AD mice ^22^. Together, this study defines a senescence-associated stress state in the human brain that tracks dementia, links it to lipid peroxidation, and provides a readout for testing therapies that modify senescence rather than remove senescent cells.

## Results

### Integrating senescence-related expression across brain cell types distinguishes AD from cognitively normal aging and tracks pathology and cognition

We assembled single-nucleus transcriptomes from three human cohorts, ROSMAP, PsychAD, and SEA-AD (Fig. 1A–B; Tables S1–S4). ROSMAP diagnoses were harmonized to PsychAD criteria using dementia status and amyloid or tau pathology, and SEA-AD retained its own diagnostic definitions for independent validation. Cell annotations were harmonized across cohorts at subtype resolution.

**Figure 1.**
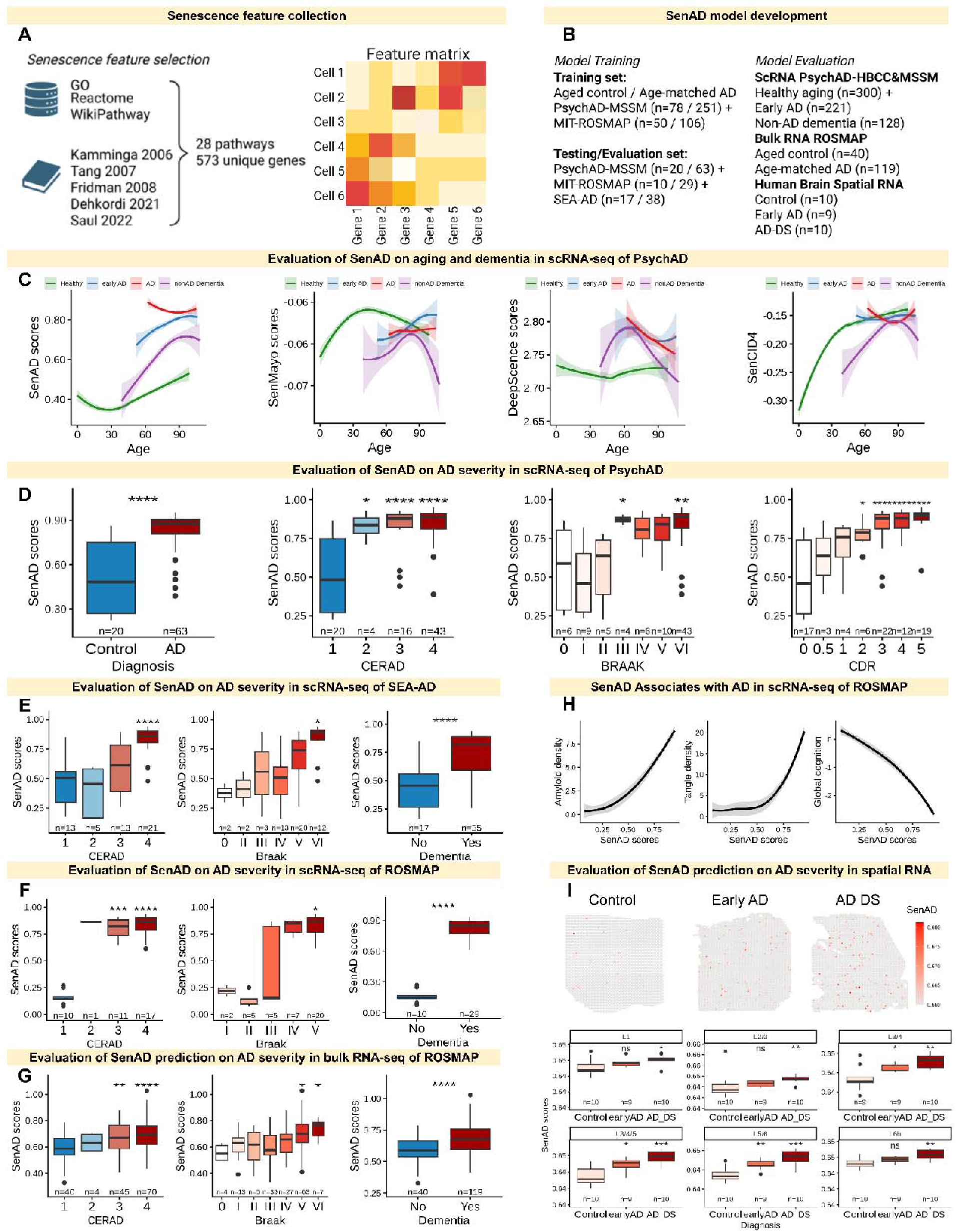
SenAD tracks brain aging, Alzheimer’s pathology, and cognitive decline across human cohorts and transcriptomic modalities. **(A)** Construction of the senescence-related feature space. Senescence-associated genes were collected from Gene Ontology (GO), Reactome, WikiPathways, and published senescence gene sets, resulting in 28 pathways comprising 573 unique genes. Gene expression was summarized at cell-type resolution to construct the cell type by gene feature matrix used for SenAD modeling. **(B)** SenAD model training and evaluation design. ROSMAP and PsychAD-MSSM subjects were randomly divided into training and held-out evaluation sets, with 80% used for model training and 20% reserved for evaluation. The independent SEA-AD cohort was used exclusively for external evaluation. **(C)** Comparison of age-associated trajectories of SenAD, SenMayo, DeepScence, and SenCID4 scores across cognitively healthy individuals, early AD, AD dementia, and non-AD dementia in the broader PsychAD cohort. Lines represent fitted age-associated trajectories, with shaded bands indicating uncertainty around the fitted curves. SenAD was trained using age-matched AD and control subjects without younger healthy individuals, early AD, or non-AD dementia subjects in the training set. **(D)** Evaluation of SenAD in single-nucleus RNA-seq data from the PsychAD cohort. SenAD scores are compared between cognitively normal controls and AD subjects and across CERAD plaque burden, Braak stage, and clinical dementia rating (CDR). **(E)** Evaluation of SenAD in single-nucleus RNA-seq data from the independent SEA-AD cohort. SenAD scores are shown across CERAD plaque burden, Braak stage, and dementia status. **(F)** Evaluation of SenAD in held-out ROSMAP single-nucleus RNA-seq subjects. SenAD scores are shown across CERAD plaque burden, Braak stage, and dementia status. **(G)** Cross-modality evaluation of SenAD using ROSMAP bulk RNA-seq. Bulk-derived SenAD scores are shown across CERAD plaque burden, Braak stage, and dementia status. **(H)** Associations between SenAD scores and continuous AD-related phenotypes in ROSMAP, including amyloid density, neurofibrillary tangle density, and global cognition. Lines represent fitted associations (LOWESS regression) with shaded confidence intervals. **(I)** Application of the bulk-derived SenAD model to human brain spatial transcriptomics. Top, spatial annotation of cortical layers in control, early AD, and Down syndrome AD (AD_DS) samples. Bottom, subject-level SenAD scores across cortical layers and diagnostic groups. Boxplots show the median and interquartile range. Statistical comparisons were performed at the subject level using two-sided Wilcoxon rank-sum tests, with each group compared against the designated reference group, typically the first group shown in each plot. Statistical significance is indicated as ns, not significant; P < 0.05 (*), P < 0.01 (**), P < 0.001 (***), and P < 0.0001 (****)

We first asked whether canonical senescence signatures distinguish AD from cognitively normal aging. They changed in different directions across cell types (Figures S1 and S2). The fraction of nuclei expressing CDKN1A, CDKN2A, CDKN2D, or TP53 did not rise consistently in AD and, in PsychAD, was lower in excitatory and inhibitory neurons (Figure S1). In AD, senescence-response scores rose in excitatory neurons (p = 0.0096; Figure S2A), particularly upper-layer intratelencephalic and deep-layer corticofugal subtypes (p < 0.001), and in mature oligodendrocytes (p < 0.01; Figure S2D). Microglia and T cells showed modest increases (p < 0.05), whereas senescence-suppressive signaling fell in astrocytes (p = 1.8 × 10⁻□; Figure S2B) and senescence-initiating scores did not change in inhibitory neurons (p = 0.25; Figure S2C). Because these changes move in opposite directions, averaging senescence markers across cells obscures the disease signal. We therefore built models that combine senescence-related gene expression across all cell subtypes within each individual.

We compared random forest, XGBoost, elastic net, and k-nearest neighbor classifiers trained on 573 senescence-related genes across cell subtypes. Random forest and XGBoost performed best in cross-validation (AUC 0.84–0.86; Figure S3A–F). In held-out ROSMAP and PsychAD-MSSM subjects and in the independent SEA-AD cohort, these models reached AUCs of 0.74–0.76, 0.90–0.93, and 0.77–0.86, respectively, whereas established senescence signatures ranged from 0.48 to 0.72 (Figure S3G). We designated the XGBoost model trained on ROSMAP and PsychAD-MSSM as SenAD. SenAD produces one score per individual, reflecting senescence-related expression across that person’s brain cells rather than the number of senescent cells.

We next examined SenAD across the full PsychAD cohort, including younger healthy individuals, early AD, and non-AD dementia (Fig. 1C). In cognitively healthy individuals, SenAD scores rose gradually with age (slope 0.012 per year, ages 30–70). Scores rose more steeply in early AD (0.028 per year) and non-AD dementia (0.032 per year), and remained high without further increase in AD dementia (−0.010 per year, ages 60–100). SenAD distinguished early AD (AUC 0.938) and non-AD dementia (AUC 0.815) from cognitively healthy individuals, outperforming SenMayo, DeepScence, and SenCID4 (AUC 0.53–0.66; Figure S3H). SenAD therefore captures a gradual age-related signal and a stronger signal shared across dementias.

SenAD scores tracked disease severity. In PsychAD, scores were higher in AD than in controls (p < 0.0001) and increased with CERAD plaque score, Braak stage, and clinical dementia rating (Fig. 1D). The same relationships held in SEA-AD (Fig. 1E) and in held-out ROSMAP subjects (Fig. 1F). The signal was preserved in bulk tissue: a SenAD model translated to bulk RNA-seq in ROSMAP individuals with matched single-nucleus data (40 controls and 119 with AD) tracked CERAD, Braak stage, and dementia (p < 0.0001 for dementia; Fig. 1G; Table S4). In ROSMAP, SenAD scores also increased with quantitative amyloid and tangle density and decreased with global cognition (Fig. 1H).

In human spatial transcriptomes, SenAD scores differed between control, early AD, and Down syndrome-associated AD tissue, most strongly in cortical layers 3 to 6 (Fig. 1I). Effects were smaller than in single-nucleus and bulk data but in the same direction.

SenAD scores were higher in females than males (PsychAD p = 2.6 × 10⁻¹□; ROSMAP p = 0.013) and in APOE ε4 carriers, particularly ε4 homozygotes (Figure S4). Within diagnostic groups, APOE differences were no longer significant except for ε4/ε4 in PsychAD early AD, and the sex difference was attenuated, remaining only among PsychAD controls (p = 1 × 10□□) and ROSMAP AD (p = 0.029). These differences therefore largely reflect differences in disease prevalence. Together, SenAD integrates senescence-related expression across brain cell types into a person-level score that tracks AD pathology and cognitive decline across cohorts and transcriptomic platforms.

### SenAD features converge on stress signaling across neurons, microglia, and vascular cells

To understand what SenAD captures, we examined the top 10% of features ranked by SHAP importance. Cellular senescence was the most enriched biological process, followed by vasculature development, inflammatory responses, regulation of MAPK signaling, programmed cell death, epithelial cell proliferation, responses to chemical and oxidative stress, p53-mediated signaling, and p38 MAPK signaling (Fig. 2A). Enrichment of epithelial cell proliferation, a Gene Ontology term driven here largely by endothelial and vascular genes, further pointed to the vasculature. These processes shared many genes (Fig. 2B). Cellular senescence overlapped most extensively with oxidative stress, and MAPK and p53 signaling connected senescence with stress and checkpoint control. The features that distinguish AD therefore form one interconnected stress network rather than separate senescence programs.

**Figure 2.**
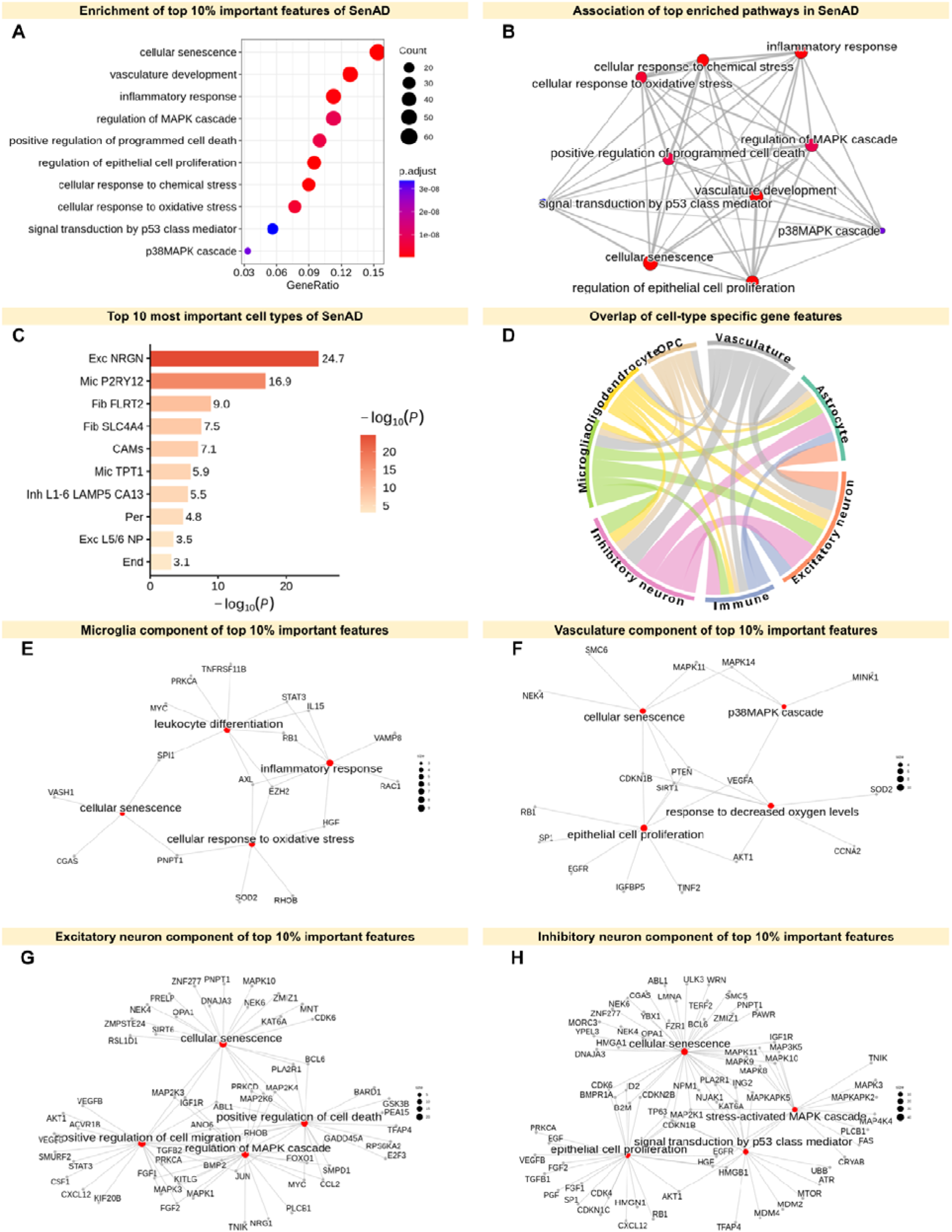
SenAD identifies interconnected senescence, stress-response, and cell-type-specific features. **(A)** Functional enrichment analysis of the top 10% of SenAD features ranked by SHAP importance. Enriched biological processes include cellular senescence, oxidative stress, MAPK-related signaling, and vascular-associated processes, indicating that features contributing most strongly to AD discrimination extend beyond canonical senescence biology. **(B)** Network representation of the overlap among major enriched biological concepts identified from SenAD-important features. Connections represent shared genes between enriched terms, highlighting the molecular convergence of cellular senescence with oxidative stress, MAPK signaling, and vascular-associated biology. **(C)** Enrichment of SenAD-important genes across high-resolution brain cell types. For each cell type, the observed number of unique SenAD-important genes was compared with the expected number based on its proportion of highly variable genes (HVGs) across all cell types. The expected count was calculated as the total number of SenAD-important cell-type-gene pairs multiplied by the fraction of HVGs assigned to that cell type. A chi-square-based statistic, χ² = (observed - expected)² / expected, was evaluated using a chi-square distribution with one degree of freedom. The 10 cell types with the lowest nominal p values are shown, ranked by −log₁₀(P). **(D)** Cross-cell-type overlap of SenAD-important features. Connections indicate informative features shared between cell types, revealing coordinated molecular signals across neuronal and non-neuronal compartments, including glial and vascular-associated populations. **(E-H)** Cell-type specific enrichment analysis of SenAD features derived from microglia, vascular, excitatory and inhibitory cells of the top 10% of SenAD features ranked by SHAP importance.

We then asked which cell types carry this signal, scoring each subtype by its enrichment for important features relative to its number of highly variable genes (Fig. 2C). NRGN-expressing excitatory neurons (Exc NRGN) contributed most, followed by P2RY12-expressing homeostatic microglia (Mic P2RY12). Vascular-associated populations were prominent, including FLRT2- and SLC4A4-expressing fibroblasts, CNS-associated macrophages, pericytes, and endothelial cells. A second microglial population (Mic TPT1), LAMP5 CA13 inhibitory neurons, and L5/6 near-projecting excitatory neurons also contributed. Many important genes were shared across neuronal, glial, immune, and vascular compartments (Fig. 2D), indicating that the same stress pathways are engaged across different cell types in the AD brain.

Each compartment, however, contributed a distinct combination of processes. Microglial features were enriched for inflammatory responses, leukocyte differentiation, oxidative stress, and senescence, involving STAT3, SPI1, IL15, RAC1, and SOD2 (Fig. 2E). Vascular features were enriched for senescence, p38 MAPK signaling, epithelial cell proliferation, and responses to low oxygen, involving MAPK11, MAPK14, VEGFA, SOD2, and PTEN (Fig. 2F). Excitatory neuron features were enriched for senescence, MAPK regulation, cell death, and cell migration, involving MAPK1, MAPK3, JUN, and NRG1 (Fig. 2G). Inhibitory neuron features were enriched for stress-activated MAPK signaling, p53 signaling, and epithelial cell proliferation, involving MAPK8, MAPK9, MAPK10, CDKN1B, TP63, and EGFR (Fig. 2H).

Together, SenAD integrates distinct senescence-associated programs from neurons, microglia, and vascular cells that converge on oxidative stress and MAPK signaling. This convergence led us to ask which lipid and metabolic processes accompany the SenAD state.

### The SenAD state is accompanied by oxidative lipid damage and phospholipid remodeling in the human brain

To probe which lipid and metabolic processes accompany the SenAD state, we related SenAD scores to brain metabolomic and lipidomic profiles from the same ROSMAP individuals (n = 204 for metabolomic; n = 195 for phospholipid; n = 203 for oxylipin) ^23–25^. Among 19 metabolites involved in antioxidant defense and redox regulation, SenAD scores correlated positively with glutamate (Spearman ρ = 0.435, FDR < 0.0001), dehydroascorbate (ρ = 0.336, FDR < 0.0001), ophthalmate (ρ = 0.268, FDR < 0.001), methionine (ρ = 0.194), and cysteine-glutathione disulfide (ρ = 0.187), and negatively with the antioxidants ergothioneine (ρ = −0.187) and alpha-tocopherol (ρ = −0.208) (Fig. 3A). SenAD scores also correlated with products of lipid peroxidation and cholesterol oxidation, including 7-hydroxycholesterol (ρ = 0.380, FDR < 0.0001), 4-hydroxynonenal-glutathione (ρ = 0.265, FDR < 0.001), 12-HHTrE (ρ = 0.245, FDR < 0.01), 15-KETE (ρ = 0.227), and 9- and 13-HODE (ρ = 0.200; both FDR < 0.01) (Fig. 3A; Figure S5A). Higher SenAD scores therefore accompany depleted antioxidant defenses and greater oxidative lipid damage.

**Figure 3.**
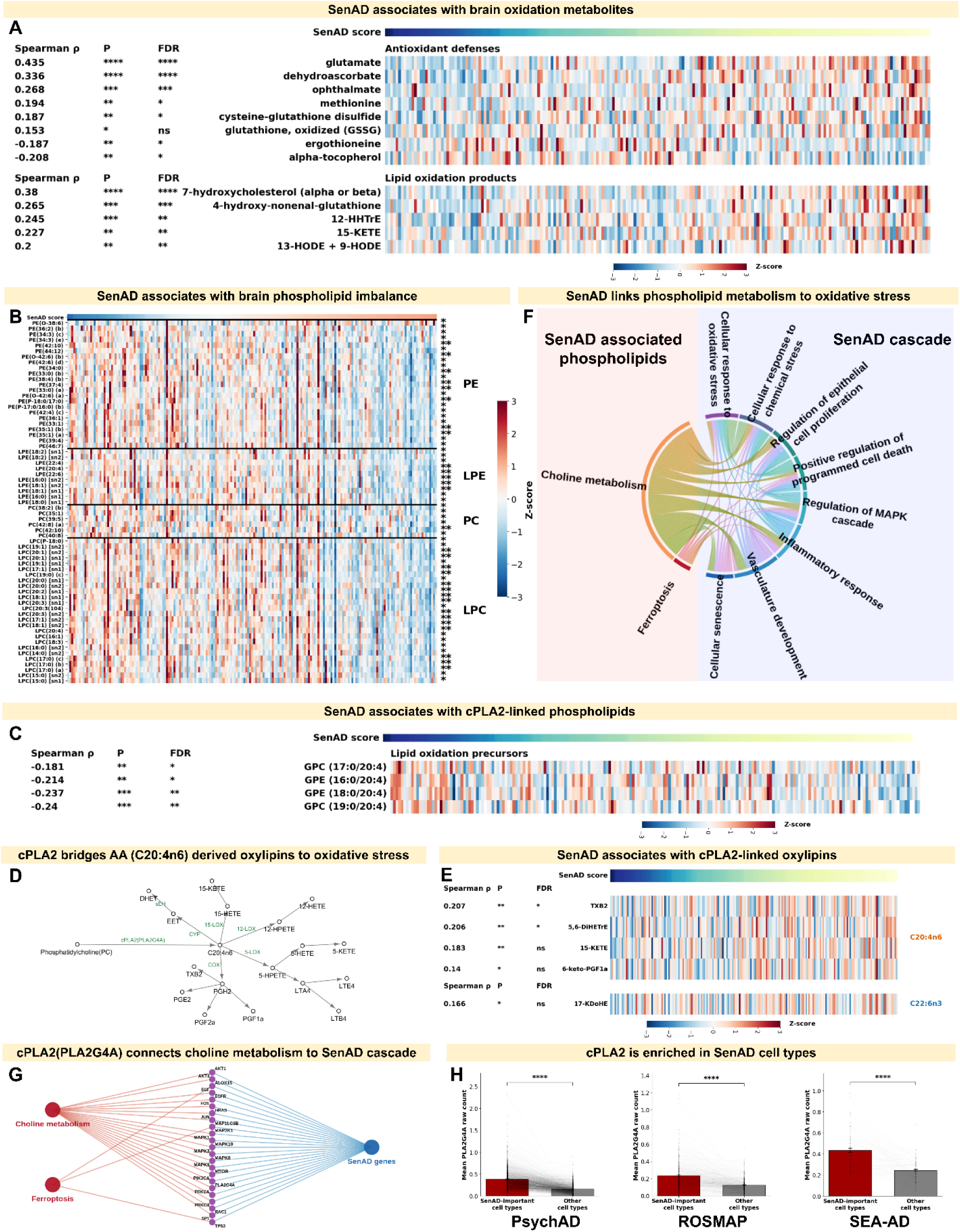
SenAD links oxidative stress, phospholipid metabolism, and oxylipin signaling to cPLA2 as a potential therapeutic target in Alzheimer’s disease. **(A)** Heatmaps showing associations between SenAD scores and brain metabolites involved in antioxidant defenses (top) and lipid oxidation (bottom). Antioxidant-related metabolites include glutamate, dehydroascorbate, ophthalmate, methionine, cysteine-glutathione disulfide, oxidized glutathione (GSSG), ergothioneine, and alpha-tocopherol. Lipid oxidation metabolites include 7-hydroxycholesterol (alpha or beta), 4-hydroxy-nonenal-glutathione, 12-HHTrE, 15-KETE, and 13-HODE + 9-HODE. Columns represent individual samples ordered by SenAD score, and rows represent metabolites. Color intensity indicates Z-score-normalized metabolite abundance (red, higher; blue, lower). Spearman correlation coefficients (ρ), nominal *P* values, and Benjamini-Hochberg false discovery rate (FDR)-adjusted significance are shown. Additional metabolites included in the analyses are presented in Figure S5A. **(B)** Heatmap showing associations between SenAD scores and brain phospholipid species, including phosphatidylethanolamine (PE), lysophosphatidylethanolamine (LPE), phosphatidylcholine (PC), and lysophosphatidylcholine (LPC). Columns represent individual samples ordered by SenAD score, and rows represent lipid species grouped by phospholipid class. Color intensity indicates Z-score-normalized lipid abundance (red, higher; blue, lower). Asterisks indicate statistically significant associations with SenAD scores. **(C)** Heatmap showing associations between SenAD scores and selected arachidonic acid-containing phospholipids, including GPC (17:0/20:4), GPE (16:0/20:4), GPE (18:0/20:4), and GPC (19:0/20:4). Columns represent individual samples ordered by SenAD score. Color intensity indicates Z-score-normalized lipid abundance. Spearman correlation coefficients (ρ), nominal *P* values, and FDR-adjusted significance are shown. Additional phospholipid species are presented in Figure S5A. **(D)** Schematic illustrating cPLA2-associated arachidonic acid (C20:4n6) metabolism and downstream oxylipin biosynthesis. Cytosolic phospholipase A2 (cPLA2, encoded by *PLA2G4A*) participates in the release of arachidonic acid from membrane phospholipids. Downstream cyclooxygenase (COX), lipoxygenase (LOX), and cytochrome P450 (CYP) pathways generate bioactive lipid mediators, including prostaglandins, thromboxanes, hydroxyeicosatetraenoic acids (HETEs), and leukotrienes. **(E)** Heatmap showing associations between SenAD scores and differences in scaled abundance of selected PUFA-derived oxylipins relative to their corresponding fatty-acid precursors, including thromboxane B2 (TXB2), 5,6-DiHETrE, 15-KETE, 6-keto-PGF1α, and 17-KDoHE. Relative oxylipin measures were calculated as scaled oxylipin abundance minus scaled precursor fatty-acid abundance. Oxylipins are grouped according to their corresponding precursors, including arachidonic acid (C20:4n6) and docosahexaenoic acid (C22:6n3). Columns represent individual samples ordered by SenAD score, and color intensity indicates Z-score-normalized relative oxylipin measures. Additional oxylipins are presented in Figure S5B. Spearman correlation coefficients (ρ), nominal P values, and FDR-adjusted significance are shown. **(F)** Circos plot illustrating gene overlap between phospholipid metabolism and SenAD-enriched stress-response pathways. The left sectors represent choline metabolism and ferroptosis-related pathways, while the right sectors represent SenAD-enriched biological processes, including cellular senescence, inflammatory responses, MAPK signaling, vascular development, and cellular responses to oxidative and chemical stress. Connections indicate shared genes between pathways. **(G)** Gene network illustrating connections between choline metabolism, ferroptosis-related pathways, and SenAD-associated gene features. Intermediate nodes represent genes shared between lipid metabolic pathways and the SenAD transcriptional network, including *PLA2G4A* and MAPK-related signaling components. Edges indicate pathway membership and gene overlap. **(H)** Comparison of *PLA2G4A* expression between SenAD-important cell types (Exc NRGN, Mic P2RY12, Fib FLRT2, Fib SLC4A4, CAMs, Mic TPT1, Inh L1-6 LAMP5 CA13, Per, Exc L5/6 NP, and End) and other brain cell types across three independent human single-nucleus RNA-seq cohorts: PsychAD, ROSMAP, and SEA-AD. Bars represent mean *PLA2G4A* expression in SenAD-important cell types (red) and other cell types (gray), with individual observations and paired comparisons shown. Higher *PLA2G4A* expression was observed in SenAD-important cell types across all three cohorts. For metabolite and lipid association analyses, statistical significance was assessed using two-sided Spearman rank correlations, with Benjamini-Hochberg correction applied within the corresponding metabolite groups. Significance is indicated as *P* or FDR < 0.05 (\**), < 0.01 (**), < 0.001 (\*\*\**), and < 0.0001 (****); ns, not significant. Heatmap color scales represent Z-score-normalized abundances.

SenAD scores were also associated with selected species of phosphatidylcholine (PC), phosphatidylethanolamine (PE), and their lysophospholipids (LPC, LPE), rather than with total phospholipid abundance (Fig. 3B), indicating remodeling of membrane phospholipids. Phospholipids containing arachidonic acid (20:4) were lower in individuals with higher SenAD scores (4 of 16 species at FDR < 0.05; none higher), including PC 17:0/20:4 (ρ = −0.181), PE 16:0/20:4 (ρ = −0.214), PE 18:0/20:4 (ρ = −0.237), and PC 19:0/20:4 (ρ = −0.240; all FDR < 0.05) (Fig. 3C; Figure S5A).

Arachidonic acid released from membrane phospholipids is converted by cyclooxygenase, lipoxygenase, and cytochrome P450 enzymes into prostaglandins, thromboxanes, and hydroxyeicosatetraenoic acids (Fig. 3D). The release step is catalyzed by cytosolic phospholipase A2 (cPLA2, encoded by PLA2G4A), which is activated by MAPK phosphorylation ^20, 21^. Consistent with increased release and metabolism of arachidonic acid, SenAD scores correlated with oxylipins relative to their precursor fatty acids, including TXB2 (ρ = 0.207) and 5,6-DiHETrE, a cytochrome P450 and soluble epoxide hydrolase product (ρ = 0.206; both FDR < 0.05), with similar trends for 15-KETE, 6-keto-PGF1α, and the DHA-derived 17-KDoHE (Fig. 3E; Figure S5B).

At the gene level, choline metabolism and ferroptosis pathways shared many genes with the senescence, oxidative stress, inflammatory, MAPK, and vascular processes enriched among SenAD features (Fig. 3F). PLA2G4A and MAPK pathway genes were among the genes linking these lipid pathways to the SenAD network (Fig. 3G). Finally, in all three human single-nucleus cohorts, PLA2G4A expression was higher in the cell types that contributed most to SenAD than in other brain cell types (all p < 0.0001; Fig. 3H).

Together, lower arachidonic acid-containing phospholipids, higher oxylipins and lipid peroxidation products, and enrichment of PLA2G4A in SenAD-driving cell types point to cPLA2 as a link between the SenAD stress network and oxidative lipid damage. We therefore examined cPLA2 in AD mouse models.

### The SenAD signal is conserved in AD mouse models and tracks *Pla2g4a* and oxidative stress

We next examined whether the human-derived SenAD signal appears in mouse models of amyloid pathology. Applying the bulk SenAD model to cortical and hippocampal transcriptomes from 5xFAD mice (GSE168137; syn26943950), we found higher SenAD scores than in wild-type controls (Fig. 4A–B). In the hippocampus, scores were elevated from 4 months and remained elevated at 8 and 12 months, but not at 18 months. In the cortex, scores were elevated at 8, 12, and 18 months. 5xFAD mice carrying the Trem2 R47H risk variant showed a similar increase in the hippocampus at 12 months, whereas no genotype differed from wild type at 4 months (Fig. 4A–B, right).

**Figure 4.**
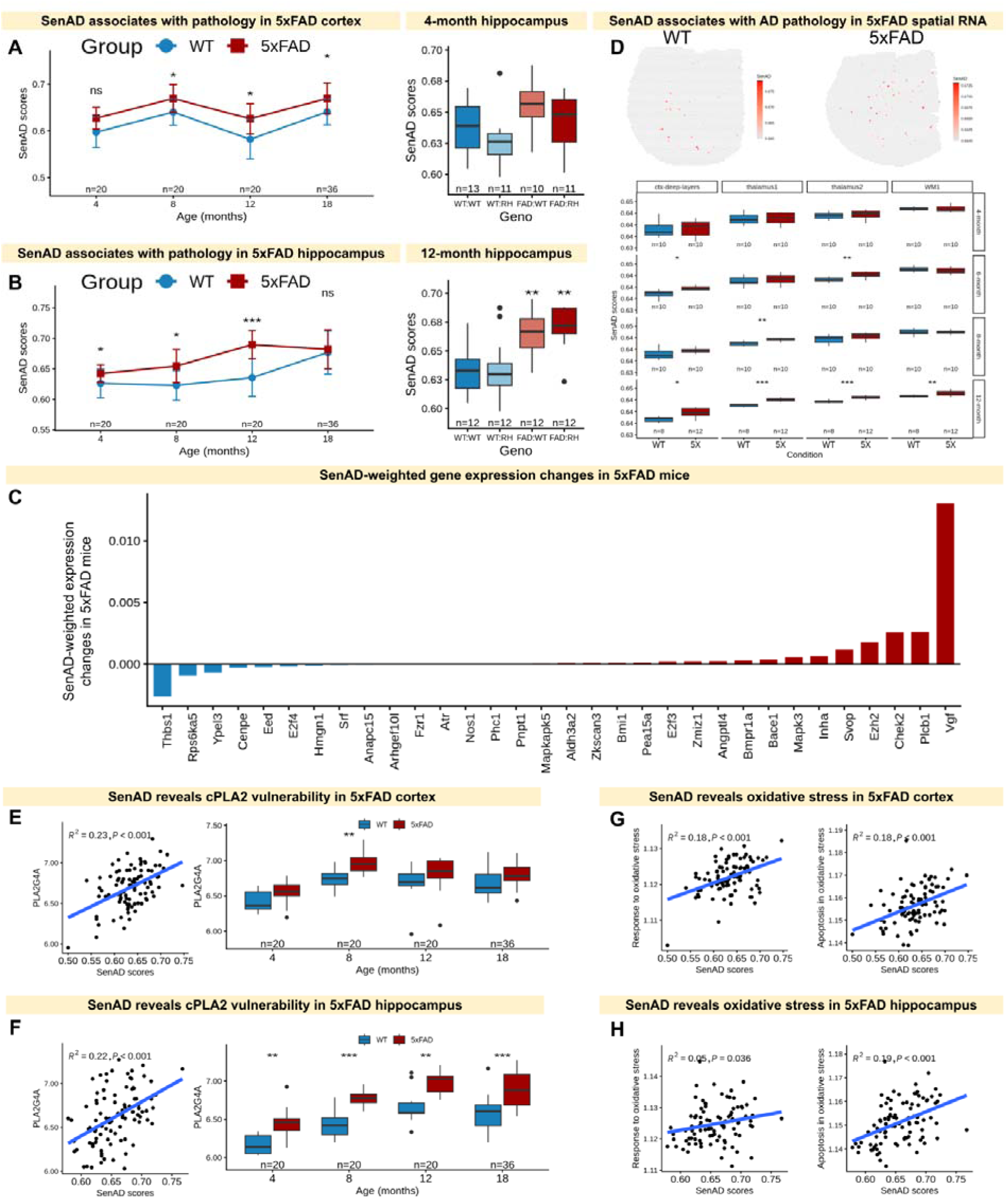
SenAD is conserved in mouse models of AD and is associated with cPLA2 and oxidative stress. **(A–B)** Application of the bulk-translated SenAD model to 5xFAD mouse bulk RNA-seq data from cortex (A) and hippocampus (B) across 4, 8, 12, and 18 months of age. SenAD scores were compared between 5xFAD and wild-type (WT) mice at each age (total n = 20, 20, 20, and 36, respectively). Additional hippocampal comparisons included WT, Trem2-R47H, 5xFAD, and 5xFAD/Trem2-R47H mice at 4 months (n = 13, 11, 10, and 11, respectively) and 12 months (n = 12 per genotype). **(C)** SenAD-weighted gene expression changes in 5xFAD compared with WT mice. For each gene in the bulk-translated SenAD model, the DESeq2-derived log2 fold change (5xFAD versus WT) was multiplied by its corresponding SenAD model coefficient (β). Positive values indicate changes predicted to increase SenAD scores, whereas negative values indicate changes in the opposite direction. **(D)** Application of the bulk-translated SenAD model to mouse spatial transcriptomic data. SenAD scores are compared between 5xFAD and WT mice across annotated brain regions and ages. Sample sizes are indicated in the plots. **(E–F)** Associations between SenAD scores and *Pla2g4a* expression in mouse cortex (E) and hippocampus (F). Correlations were calculated by pooling WT and 5xFAD mice across all available ages (4, 8, 12, and 18 months). Age-stratified comparisons of *Pla2g4a* expression between genotypes are shown alongside the correlations. **(G–H)** Associations between SenAD scores and oxidative stress-related pathway activity in mouse cortex (G) and hippocampus (H). Correlations were calculated by pooling WT and 5xFAD mice across all available ages. Each data point represents an individual mouse. Statistical comparisons between genotypes were performed using two-sided Wilcoxon rank-sum tests. Correlations were evaluated using linear regression, with coefficients of determination (R²) and corresponding *P* values shown. Statistical significance is indicated as ns, not significant; *P < 0.05 (*), P < 0.01 (**), P < 0.001 (***), and P < 0.0001 (****)*.

To identify the genes driving this increase, we multiplied each gene’s 5xFAD-versus-wild-type log2 fold change by its SenAD coefficient. Positive values mark changes that raise the SenAD score, and negative values mark changes that lower it (Fig. 4C). Vgf contributed most, followed by Plcb1, Chek2, Ezh2, and Svop, whereas Thbs1, Rps6ka5, and Ypel3 contributed to the opposite direction. These genes span neuronal signaling, DNA damage checkpoints, and chromatin regulation, extending beyond canonical senescence markers.

In mouse spatial transcriptomes (GSE233208), SenAD scores were higher in 5xFAD than wild-type mice in deep cortical layers, thalamus, and white matter (Fig. 4D). Differences were restricted to selected cortical and thalamic regions at 6 and 8 months and extended across most regions by 12 months.

Across mice, SenAD scores correlated with Pla2g4a expression in the cortex (R² = 0.23, p < 0.001; Fig. 4E) and hippocampus (R² = 0.22, p < 0.001; Fig. 4F), and Pla2g4a was higher in 5xFAD than wild-type mice in the cortex at 8 months and in the hippocampus at 4, 8, 12, and 18 months. SenAD scores also correlated with oxidative stress pathway activity. In the cortex, scores tracked cellular responses to oxidative stress (R² = 0.18, p < 0.001) and oxidative stress-induced apoptosis (R² = 0.18, p < 0.001) (Fig. 4G). In the hippocampus, the association was strong for oxidative stress-induced apoptosis (R² = 0.19, p < 0.001) and weaker for responses to oxidative stress (R² = 0.05, p = 0.036) (Fig. 4H).

Thus, the SenAD signal identified in human brain was conserved in mice with amyloid pathology, spread across brain regions with age, and tracked Pla2g4a expression and oxidative stress. These results set up a direct test of whether inhibiting cPLA2 lowers the SenAD state.

### cPLA2 inhibition lowers the SenAD state, lipid peroxidation, and MAPK activation in E4FAD mice

To test whether the SenAD state depends on cPLA2 activity, we treated E4FAD mice, which carry human APOE4 on a 5xFAD background, with the potent cPLA2 inhibitor BRI-50460 (10 mg/kg/day by oral gavage) or vehicle from 7 to 9 months of age (n = 5 per group; female) ^22^. Phosphorylated and total cPLA2 were higher in vehicle-treated E4FAD mice than in E4 controls, and treatment lowered phosphorylated cPLA2 in the cortex without changing total cPLA2 (Figure S6). Treatment also lowered SenAD scores (p = 0.012; Fig. 5A). Coefficient-weighted expression changes showed that treatment shifted several SenAD genes in the score-lowering direction, most strongly Plcb1, Vgf and Chek2, whereas Ezh2 and Bmi1 shifted in the opposite direction (Fig. 5B). Plcb1 and Vgf were also among the top contributors to the SenAD increase in 5xFAD mice (Fig. 4C), as were *Chek2* and *Svop*. Treatment therefore shifted four of the five genes that contributed most to the disease-associated increase in the opposite direction.

**Figure 5.**
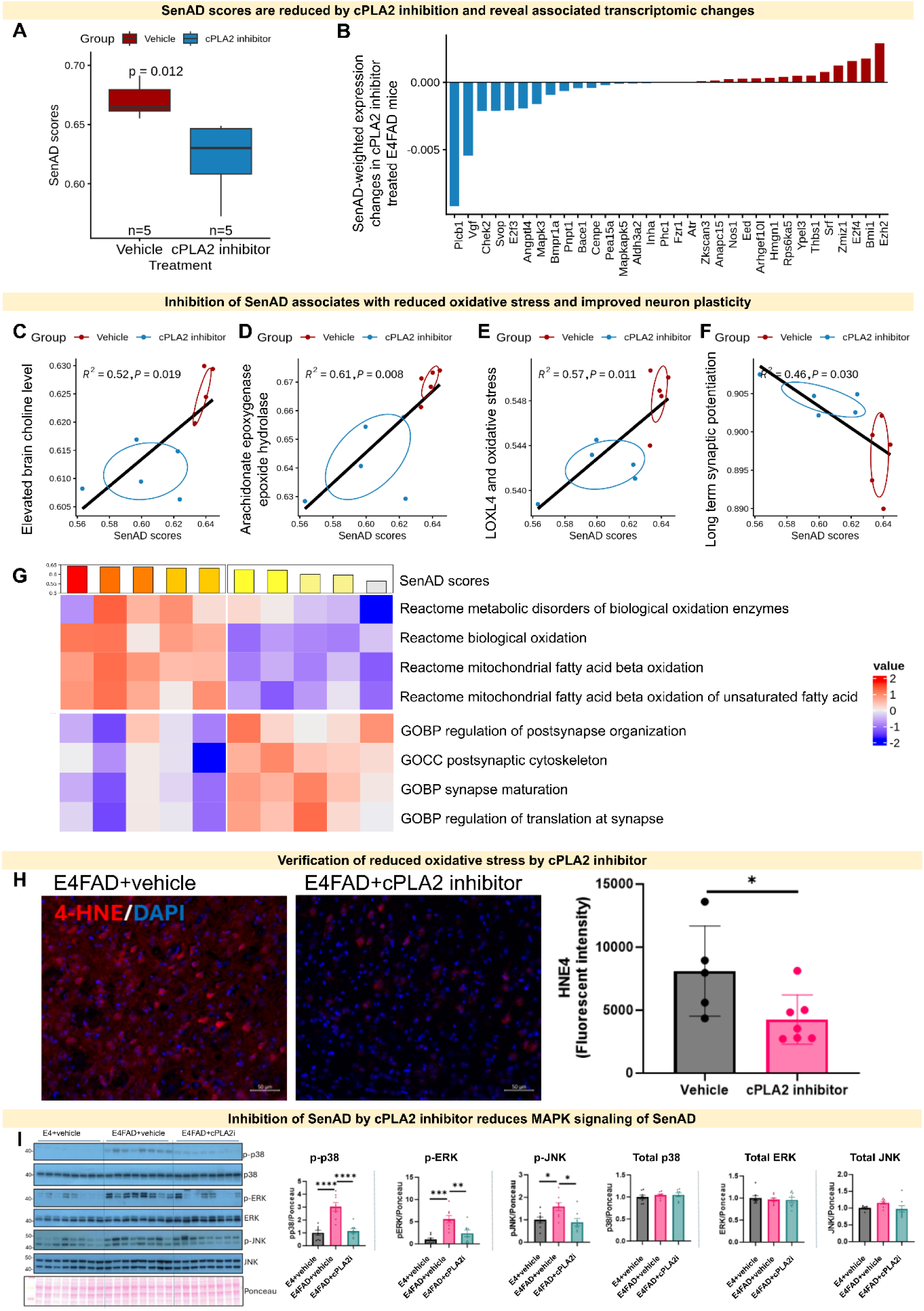
cPLA2 inhibition reduces SenAD scores and is associated with mitigated oxidative stress and synaptic gene programs. **(A)** SenAD scores in vehicle and cPLA2 inhibitor-treated E4FAD mice. SenAD scores were significantly reduced following cPLA2 inhibition. Statistical significance was assessed using a two-sided Wilcoxon rank-sum test. **(B)** SenAD-weighted gene expression changes in cPLA2 inhibitor-treated E4FAD mice compared to the vehicle-treated group. For each SenAD bulk-translated linear model gene, the DESeq2-derived log2 fold change for cPLA2 inhibitor-treated versus vehicle-treated mice was multiplied by its corresponding SenAD model coefficient (β) (Table S5). Positive values indicate AD-associated expression changes in the direction predicted to increase the SenAD signature, whereas negative values indicate changes in the opposite direction. **(C-F)** Associations between SenAD scores and pathway scores for elevated brain choline level (C), arachidonate epoxygenase and epoxide hydrolase activity (D), LOXL4-related oxidative stress (E), and long-term synaptic potentiation (F). Points are colored by the treatment group. Ellipse indicates 50% confidence ellipse. N= 5 per group. **(G)** Heatmap showing lipid oxidation-related and synaptic function-related pathway activity across vehicle and cPLA2 inhibitor-treated samples ordered by SenAD score. Pathways include biological oxidation, beta oxidation of fatty acid, regulation of postsynapse organization, postsynaptic cytoskeleton, synapse maturation, and regulation of translation at the synapse. Color represents standardized pathway activity (z-score). **(H)** Representative immunofluorescence images showing 4-hydroxynonenal (4-HNE) staining in brain tissue from vehicle- and BRI-50460-treated E4FAD mice. 4-HNE is a marker of lipid peroxidation and oxidative lipid damage. Quantification of 4-HNE immunofluorescence intensity demonstrates reduced lipid peroxidation following cPLA2 inhibition. Statistical significance was assessed using a two-sided Wilcoxon rank-sum test. **(I)** Western blot analysis of MAPK signaling in E4 vehicle, E4FAD vehicle, and E4FAD cPLA2 inhibitor-treated mice (cPLA2i). Representative immunoblots and quantification are shown for phosphorylated and total p38, ERK, and JNK. Ponceau staining is shown as a protein-loading reference. Phosphorylated MAPK proteins were quantified relative to Ponceau staining, with corresponding total MAPK protein levels also shown. Statistical significance was assessed using a two-sided Wilcoxon rank-sum test. Each data point represents an individual mouse, with mice serving as independent biological replicates. Statistical significance is indicated as *P* < 0.05 (\**), P < 0.01 (**), P < 0.001 (\*\*\**), and *P* < 0.0001 (****).

Across all treated and vehicle mice, SenAD scores correlated positively with a gene set for elevated brain choline level (R² = 0.52, p = 0.019; Fig. 5C), arachidonate epoxygenase and epoxide hydrolase activity (R² = 0.61, p = 0.008; Fig. 5D), and LOXL4-related oxidative stress (R² = 0.57, p = 0.011; Fig. 5E), and negatively with long-term synaptic potentiation (R² = 0.46, p = 0.03; Fig. 5F). Vehicle-treated mice clustered at higher SenAD scores and lipid oxidation activity, and inhibitor-treated mice at lower SenAD scores and higher long-term potentiation activity. The epoxygenase and epoxide hydrolase pathway produces dihydroxy metabolites such as 5,6-DiHETrE, which tracked SenAD scores in human brain (Fig. 3E). Pathway analysis showed the same pattern (Fig. 5G). Metabolic oxidation programs (biological oxidation) and fatty acid beta-oxidation were lower after treatment. Synaptic programs (postsynapse organization, postsynaptic cytoskeleton, synapse maturation, and local translation at the synapse) were higher.

We then asked whether these transcriptional changes were reflected in tissue. Immunofluorescence for 4-hydroxynonenal (4-HNE), an aldehyde produced by lipid peroxidation, was lower in the brains of inhibitor-treated mice than in vehicle-treated mice (Fig. 5H). This matches the higher 4-hydroxynonenal-glutathione seen in human brains with high SenAD scores (Fig. 3A). Finally, because MAPK signaling was prominent among SenAD features and activates cPLA2, we measured MAPK phosphorylation. Phosphorylated p38, ERK, and JNK were higher in vehicle-treated E4FAD mice than in E4 controls without the 5xFAD transgenes, and cPLA2 inhibition lowered all three without changing total protein levels (Fig. 5I).

Thus, inhibiting cPLA2 in E4FAD mice lowered the SenAD state and reduced lipid peroxidation and MAPK activation, the processes linked to SenAD in human brain, while shifting gene expression toward synaptic maintenance. These results identify cPLA2 as a candidate target for modifying the SenAD-associated stress state.

## Discussion

Senescence in the brain has been traditionally studied by identifying senescent cells. Here, we show that combining senescence-related gene expression across all brain cell types in each individual can identify a person-level state that better tracks AD pathology and cognitive decline than cell-based senescence pathways. This state, captured by SenAD, distinguished AD from cognitively normal aging in independent cohorts, outperformed existing senescence signatures, extended to early AD and non-AD dementia, and carried over to bulk tissue, spatial data, and mouse models. In matched human brains, it was accompanied by oxidative lipid damage and lower arachidonic acid-containing phospholipids, and in AD mice it was lowered by cPLA2 inhibition.

Recent work has mapped senescence in the brain at increasing resolution. Senescence-like states have been described in excitatory neurons with tau tangles ^8^, in microglia ^9^, and in a coordinated unit of blood–brain barrier cells ^10^. The SenNet atlas has established that senescent cells take many forms depending on cell type and tissue ^12^, and senescence-related signatures in living human cortex relate to brain structure across the lifespan ^13^. These studies, and tools such as SenMayo, SenCID, DeepScence, and SenePy ^2, 14–16^, ask which cells are senescent. SenAD asks a different question: how senescence-related changes across all of a person’s brain cells combine to relate to disease. Our data show why this matters. Canonical senescence markers moved in opposite directions across cell types in AD, so cell-level scores gave weak disease signals, whereas the integrated score was strong and reproducible. SenAD rose gradually with healthy aging, more steeply in early AD and non-AD dementia, and remained high in AD dementia. It therefore captures a stress state that is shared between aging and neurodegeneration and amplified in dementia, rather than a state unique to AD.

The cell types that drove SenAD point to the neurovascular unit. NRGN-expressing excitatory neurons and homeostatic P2RY12 microglia contributed most, together with fibroblasts, CNS-associated macrophages, pericytes, and endothelial cells. Each compartment contributed different programs, inflammatory and oxidative in microglia, hypoxia-responsive and p38 MAPK-related in vascular cells, and MAPK and p53 checkpoint-related in neurons, yet many genes were shared across compartments. Shared genes do not establish communication between cells, but they indicate that the same stress pathways are engaged across neurons, glia, and vessels in the AD brain. The vascular contribution is consistent with evidence that blood–brain barrier dysfunction and vascular senescence occur early in AD ^26^.

The lipid data identify one process that unifies these responses. Higher SenAD scores were associated with lower arachidonic acid-containing phospholipids, higher oxylipins relative to their precursors, and higher products of lipid peroxidation, including 4-hydroxynonenal-glutathione and oxidized cholesterol. This pattern is consistent with increased release of arachidonic acid from membranes and its oxidation, a process catalyzed by cPLA2 and amplified by MAPK, which phosphorylates and activates cPLA2 ^20, 21^. *PLA2G4A* was enriched in SenAD-driving cell types in three cohorts, and ferroptosis and choline metabolism genes connected the lipid and transcriptional data. These findings extend our earlier work linking APOE4 to cPLA2 activation and arachidonic acid signaling ^27, 28^ by placing cPLA2 within a senescence-associated stress state measured directly in human brain.

These results bear on how senescence might be targeted in AD. Senolytic drugs that remove senescent cells have entered early clinical testing ^7^, but in the brain, removing post-mitotic neurons is not an option, and the SenNet atlas indicates that senescent cells are too varied to be cleared as a single target. Our data support an alternative senomorphic approach that modifies the stress state itself. cPLA2 inhibition lowered SenAD scores, 4-HNE levels, and phosphorylation of p38, ERK, and JNK, accompanied by reduced expression of biological oxidation and mitochondrial fatty acid beta-oxidation programs and increased expression of synaptic maintenance-related programs. Because SenAD transfers across single-nucleus, bulk, and spatial data and across species, it can serve as a common readout for testing such interventions in preclinical models and for relating them back to human brain.

### Limitations of the study

SenAD is derived from transcriptomic data and does not directly measure senescence hallmarks such as cell-cycle arrest, SA-β-gal activity, or protein-level SASP. Because it was trained to distinguish AD from controls, it prioritizes disease-informative features and may underweight canonical senescence markers. It should therefore be viewed as complementary to methods that identify senescent cells. Imputation, scaling, and batch correction were applied before the training and evaluation sets were separated. Performance in the independent SEA-AD cohort argues against major leakage, but this should be considered. SenAD rises with age, and comparisons between disease groups and cognitively healthy individuals spanning a wide age range may partly reflect age. The human analyses are cross-sectional and cannot establish whether the SenAD state drives or follows pathology. The lipidomic associations are correlational and do not measure cPLA2 activity or lipid flux. The inhibitor study used five female mice per group and a single compound, dose, and treatment duration, and did not include genetic deletion of *Pla2g4a* or behavioral outcomes. Longitudinal human data, genetic validation, and functional readouts will be needed to establish whether lowering the SenAD state benefits cognition.

## RESOURCE AVAILABILITY

### Lead contact

Requests for further information and resources should be directed to and will be fulfilled by the lead contact, Hussein Yassine.

### Materials availability

This study did not generate new unique reagents.

### Data and Code Availability

- The publicly available human single-nucleus RNA-seq datasets analyzed in this study were obtained from ROSMAP (Synapse project: syn52293417; dataset: syn52293433), PsychAD (Synapse project: syn68554477; dataset: syn68559919), and the Seattle Alzheimer’s Disease Brain Cell Atlas (SEA-AD; Synapse: syn26223298). Human and mouse spatial transcriptomic data were obtained from the Gene Expression Omnibus (GEO; GSE233208). Previously published mouse bulk RNA-seq datasets, including 5xFAD and 5xFAD/Trem2-R47H models, were obtained from GEO (GSE168137) and the AD Knowledge Portal (Synapse: syn26943950). Human brain metabolomics, phospholipidomics, and oxylipin datasets were obtained from Synapse (syn74928258, syn75253064, and syn74912028).
- Newly generated mouse RNA-seq data from the cPLA2 inhibitor study will be deposited in GEO and made publicly available upon publication.
- The source code for data processing, machine learning model development and SenAD scoring is provided as a supplementary code file (Script S1) accompanying this manuscript.

## ACKNOWLEDGMENTS

The results published here are in whole or in part based on data obtained from the AD Knowledge Portal (https://adknowledgeportal.synapse.org/). Study data were generated from the postmortem brain tissue provided by the Mount Sinai Brain Bank (MSBB), Rush Alzheimer’s Disease Center (RUSH; funding: P30AG10161, P30AG72975, R01AG15819, R01AG17917. U01AG46152, and U01AG61356), and NIMH-IRP Human Brain Collection Core (HBCC, project # ZIC MH002903). The MSBB specimens were provided through the NIH NeuroBioBank and supported by NIMH-75N95019C00049. Data collection was supported through funding by NIA grants R01AG067025 and was provided through the work of PIs Panos Roussos (Icahn School of Medicine at Mount Sinai), Vahram Haroutunian (Icahn School of Medicine at Mount Sinai), Steven Finkbeiner (Gladstone Institutes), Daifeng Wang (University of Wisconsin-Madison). PsychAD consortium was supported by R01AG067025, R01AG082185, and R01AG065582.

Study data were generated from postmortem brain tissue provided by the Religious Orders Study and Rush Memory and Aging Project (ROSMAP) cohort at Rush Alzheimer’s Disease Center, Rush University Medical Center, Chicago. This work was funded by NIH grants U01AG061356 (De Jager/Bennett), RF1AG057473 (De Jager/Bennett), and U01AG046152 (De Jager/Bennett) as part of the AMP-AD consortium, as well as NIH grants R01AG066831 (Menon) and U01AG072572 (De Jager/St George-Hyslop). This work was supported by the National Institute on Aging (RF1AG076124, R01AG055770, R01AG067063, R01AG054434, R21AG056518, and P30AG066530 to H.N.Y.; the Alzheimer’s Drug Discovery Foundation (ADDF) (GC-201711–2014197 to H.N.Y.), and donations from the Vranos and Tiny Foundations and Ms. Lynne Nauss to H.N.Y., R01GM147537 to VK, and. HNY, VK, SL are supported by U01AG094622 from NIA.

## AUTHOR CONTRIBUTIONS

Conceptualization: B.L. and H.N.Y.; Methodology and Formal Analysis: B.L.; Resources: J.B., T.C., D.L., and P.R.; Investigation: B.L.; Data Curation: B.L., J.B., T.C., and D.L.; Writing – Original Draft: B.L.; Writing – Review & Editing: B.L., S.W., Y.Z., C.S., P.R., and H.N.Y.; Supervision: C.S., P.R., and H.N.Y.; Project Administration: B.L. and H.N.Y.

B.L. and H.N.Y. conceived and designed the study. B.L. performed the computational analyses. C.S. supervised the analytical strategy. J.B., T.C., D.L., and P.R. provided access to PsychAD data and contributed to study design. X.Y., S.L., V.K., and A.S. contributed to the development of the cPLA2 inhibitor BRI-50460 used in this study. S.W. and Y.Z. assisted with manuscript revision. C.S., P.R., and H.N.Y. supervised manuscript preparation and revision.

## DECLARATION OF GENERATIVE AI AND AI-ASSISTED TECHNOLOGIES IN THE WRITING PROCESS

During the preparation of this work, the authors used OpenAI’s ChatGPT to assist with manuscript language refinement, scientific writing clarity, and code review and troubleshooting. After using this tool, the authors reviewed and edited the content as needed and take full responsibility for the content of the published article.

## SUPPLEMENTAL INFORMATION

Document S1. Supplemental Figures S1–S6

Data S1. Supplemental Tables S1–S5

Script S1. Code for SenAD model development

## Methods

### Human Alzheimer Disease Cohorts and Study Design

Single-nucleus RNA sequencing (snRNA-seq) data and associated metadata were obtained from three publicly available human Alzheimer’s disease (AD) cohorts: MIT-ROSMAP (Mathys et al., 2023), MSSM/HBCC from PsychAD (Lee et al., 2026), and SEA-AD (Gabitto et al., 2024). These datasets comprise postmortem brain samples from individuals with AD and cognitively normal controls. Analyses included individuals with complete diagnostic, neuropathological, and demographic metadata. Processed PsychAD data and metadata were downloaded from the Synapse AD Knowledge Portal (project syn68554477; dataset syn68559919). Processed ROSMAP data and metadata were obtained from Synapse (project syn52293417; dataset syn52293433). SEA-AD data from the prefrontal cortex were downloaded from the Seattle Alzheimer’s Disease Brain Cell Atlas (Hawrylycz et al., 2024; Gabitto et al., 2024).

### Harmonization of AD Diagnosis Across Cohorts

Diagnostic classifications were established using cohort-specific clinical and neuropathological information. ROSMAP diagnostic labels were harmonized to match the criteria used in PsychAD (MSSM) to ensure consistent case and control definitions across the two model-development cohorts. AD cases were required to have dementia together with evidence of amyloid (CERAD >= sparse) or tau pathology (Braak >=3). Controls were defined as individuals without dementia and with low AD neuropathological burden according to the harmonized PsychAD criteria. Individuals who did not meet the criteria for either AD or control were classified as Other. ROSMAP subjects classified as Other with matched single-nucleus and bulk RNA-seq data were included in training the bulk translation model described below.

SEA-AD diagnostic groups were defined separately using the cohort-provided Overall AD Neuropathological Change and Cognitive Status variables. AD cases were classified as individuals with dementia and high or intermediate AD neuropathological change, whereas controls were defined as individuals without dementia and with low or no AD neuropathological change. Individuals not meeting either definition were classified as Other and excluded from AD-control evaluation. These criteria were applied independently of the ROSMAP/PsychAD harmonization to accommodate differences in cohort-specific neuropathological assessments. Consequently, SEA-AD controls could exhibit elevated Braak stages despite having low overall AD neuropathological change.

A total of 1,311 human single-nucleus RNA-seq samples were included in SenAD model development and evaluation across three cohorts (Tables S1–S4). The model-development cohorts comprised 195 ROSMAP subjects (135 AD and 60 controls) and 412 age-matched PsychAD (PsychAD-MSSM) subjects (314 AD and 98 controls), which were divided into training and held-out evaluation sets. An additional 649 PsychAD subjects, including 300 cognitively healthy individuals spanning younger ages, 221 early AD subjects, and 128 non-AD dementia subjects, were used exclusively to evaluate SenAD across healthy aging and additional dementia states. The independent SEA-AD cohort contributed 55 subjects (38 AD and 17 controls) for external evaluation. ROSMAP subjects classified as Other were excluded from AD classification, although 207 subjects with matched single-nucleus and bulk RNA-seq data were used separately to train the bulk translation model.

### Single Nucleus Data Processing and Harmonized Cell Type Annotation

Gene expression matrices were processed in Scanpy. Nuclei with low numbers of detected genes, high mitochondrial transcript fractions, or other indicators of poor quality were excluded. Counts were normalized to a total of 10 per nucleus and log-transformed. Each non-ROSMAP dataset was concatenated with ROSMAP, and 3,000 highly variable genes were selected for dimensionality reduction. Principal component analysis (PCA) was performed on scaled expression values, and the resulting embeddings were harmonized across datasets to reduce batch effects. Cell-type annotations were assigned by projecting nuclei into a harmonized PCA space using the ROSMAP reference (Mathys et al., 2023).

### Senescence Gene Sets and Pathway Scoring with UCell

Senescence-related gene sets were compiled from Gene Ontology (GO), KEGG, Reactome, and WikiPathways ^29–31^, together with published senescence-related gene collections ^2, 32–34^. The selected sets covered senescence initiation, senescence responses, general cellular senescence, the senescence-associated secretory phenotype (SASP), and TP53-related senescence. These sets were used to assess enrichment of canonical senescence programs.

Senescence-related gene sets were scored using UCell across major cell types and fine-grained subtypes (Andreatta and Carmona, 2021). Scores were summarized within cell types or subtypes for each subject and combined into subject-level pathway scores. These scores were compared with AD diagnosis and the subject-level machine learning scores shown in Figure S2 and Figure S3.

### Machine Learning Framework for SenAD Modeling

Subject-level feature matrices were constructed to characterize AD-associated transcriptional patterns within senescence-related genes. The aSMC subtype was excluded before feature construction because of its low abundance. For each subject and retained cell subtype, expression of each gene was calculated as the arithmetic mean across all available nuclei assigned to that subtype. This calculation used the mean rather than the median and included zero expression values. No additional minimum nuclei threshold was applied to observed subject-subtype groups. The resulting summaries were arranged in a matrix with subjects as rows and gene-by-subtype combinations as columns. Each subject was represented by 30,942 features, comprising 573 senescence-related genes across 54 cell subtypes.

When a cell subtype was not observed in a subject, its gene-expression summaries were represented as missing values. Missing entries were imputed separately within each cohort using scikit-learn KNNImputer with n_neighbors = 20, uniform neighbor weights, and the default nan_euclidean distance metric. Subject identifiers were excluded from the imputation matrix.

Neighboring subjects were identified from their available expression features, and missing entries were estimated from the corresponding observed values in the neighboring subjects. After imputation, each gene-by-subtype feature was centered and scaled to unit variance within its cohort using StandardScaler. Imputation and scaling were performed on the cohort-level matrices before model partitioning. Missing-value imputation and feature scaling were performed without using AD diagnosis labels, ensuring that these preprocessing procedures were independent of the classification outcome. Although preprocessing was performed before the training and internal validation split, the independent SEA-AD cohort was reserved exclusively for external validation and was not used for model training or hyperparameter optimization. This external evaluation provides an additional assessment of model generalizability beyond the internally held-out ROSMAP and PsychAD samples.

Four classifiers were evaluated for distinguishing AD cases from controls: random forest (RF), XGBoost (XGB), elastic net logistic regression, and k-nearest neighbors (KNN). Eighty percent of the ROSMAP and PsychAD-MSSM data were used for model training. Models were tuned and assessed using five-fold cross-validation, and cross-validation results were used to compare their classification performance. The SEA-AD cohort was used for external evaluation. Model discrimination was assessed using the area under the receiver operating characteristic curve (ROC AUC), which summarizes discrimination across classification thresholds ^35^.

RF and XGB were used to capture nonlinear relationships and interactions among features. Elastic net logistic regression combined L1 and L2 regularization, while KNN classified subjects according to similarity in feature space. The resulting SenAD score was interpreted as a subject-level measure of AD-associated transcriptional patterns within the senescence-related feature space, rather than a classification of individual cells as senescent.

### Feature Importance and Contributions across Cell Types

SHAP-based feature importance scores were obtained from the RF and XGB models to identify informative gene-by-subtype features. Features with positive importance scores in the top 10% of the feature ranking were considered important. Overlap between the features selected by RF and XGB was quantified to assess agreement between models. Important features were mapped to their corresponding cell types to characterize cell-type-specific contributions. For each cell type, the number of important genes was adjusted for the number of highly variable genes in that cell type.

### Translation of SenAD to Bulk RNA Sequencing

To translate SenAD to bulk RNA-seq data, 366 ROSMAP subjects with matched single-nucleus and bulk transcriptomic measurements were identified using subject identifiers, and bulk expression samples were aligned by specimen identifiers. Among these, 207 subjects classified as Other under the harmonized diagnostic criteria were used to train the bulk translation model, while the remaining 159 subjects classified as AD or control were reserved exclusively for model evaluation. The continuous single-nucleus-derived SenAD score was used as the regression outcome without logit transformation.

Bulk RNA-seq counts were adjusted for batch using ComBat_seq from the sva package ^36^, with Batch as the batch variable and no biological group covariate. Batch-adjusted counts were subsequently normalized using qsmooth ^37^, with Study as the grouping factor. Predictor genes were restricted to those present in both the filtered ROSMAP single-nucleus gene list and the bulk RNA-seq expression matrix. Normalized expression values were used without an additional logarithmic transformation. Each gene was centered and scaled across all matched samples using scale(). Batch adjustment, normalization, and scaling were performed before partitioning samples into the training and evaluation sets.

The bulk translation model was fitted using elastic net linear regression with a Gaussian response distribution in the R package glmnet ^38^. The L1/L2 mixing parameter, α, was fixed at 0.2. Four-fold cross-validation within the training set was performed using cv.glmnet to select the regularization strength, λ. The selected value, lambda.min, minimized the mean cross-validated squared prediction error. The random seed was initialized before sample indexing and model fitting. The final intercept and regression coefficients were extracted at lambda.min from the model fitted to all 207 training subjects. Genes with nonzero coefficients were retained as predictors. Model performance was assessed in the reserved AD and control samples using the root mean squared error (rmse) between predicted and single-nucleus-derived SenAD scores. The bulk-translated model was subsequently used in the mouse, spatial, and pharmacological analyses.

### Spatial Transcriptomic Datasets and Analysis

Human and mouse 10x Genomics Visium data were obtained from GEO accession GSE233208 (Miyoshi et al., 2024; https://www.ncbi.nlm.nih.gov/geo/query/acc.cgi?acc=GSE233208). We used the deposited processed Seurat objects GSE233208_Human_visium_ADDS_seurat_processed.rds and GSE233208_5XFAD_seurat_processed_annotated.rds. The human dataset contains frontal cortical samples spanning control, early AD, late AD, and AD associated with Down syndrome. The mouse analysis compared 5XFAD and wild-type samples at 4, 6, 8, and 12 months. Published anatomical annotations were retained, and human diagnostic metadata were joined to the spatial metadata using sample identifiers.

For the GSE233208 datasets, expression values were extracted from the data layer of the Spatial assay in the deposited Seurat objects. The deposited preprocessing and anatomical annotations were retained. Human genes were matched to the symbol field of the bulk-model coefficient table. Mouse genes were matched using the mouse identifiers stored in the mouse gene symbol field of that table; coefficient entries lacking a mapped mouse identifier were excluded. For each available predictor gene, expression across spots was divided by the 99th percentile of its strictly positive expression values, and scaled values above 1 were capped at 1. The predictor matrix was aligned to the coefficient table, with unavailable predictors assigned zero. Spot-level SenAD scores were calculated as the fitted intercept plus the sum of scaled expression values multiplied by their corresponding bulk-model coefficients. The fitted model coefficients were used without retraining on the spatial datasets.

For regional comparisons, spot-level SenAD scores were averaged within each subject or animal and anatomical region, excluding missing scores. These subject-level mean scores were used for group comparisons, with the individual human subject or mouse serving as the biological replicate. Human comparisons were stratified by anatomical region, and mouse comparisons were additionally stratified by age. Group comparisons were performed using Wilcoxon rank-sum tests. Spatial maps were used to visualize the distribution of SenAD scores within tissue sections.

### Brain Lipidomics and Oxylipin Analysis

Human brain phospholipidomics and oxylipin data were obtained from previously published datasets (accession: syn75253064&syn74912028) ^24, 25^. Lipidomic analyses included phosphatidylcholine (PC), lysophosphatidylcholine (LPC), phosphatidylethanolamine (PE), lysophosphatidylethanolamine (LPE), and polyunsaturated fatty acid-derived oxylipins. Samples were matched to ROSMAP subjects with available SenAD scores using participant identifiers.

Because oxylipin measurements were provided as scaled abundances rather than absolute concentrations, relative oxylipin measures were calculated by subtracting the scaled abundance of the corresponding precursor fatty acid from each scaled oxylipin abundance (oxylipin − precursor). Precursor fatty acids included C18:3n3, C20:4n6, C20:5n3, and C22:6n3, according to the oxylipin group. These differences represent relative standardized lipid abundance rather than conventional molar concentration ratios.

### Human Brain Metabolomics Data

Human brain metabolomics data were obtained from the previously published study (Synapse accession: syn74928258) ^23^. Metabolite abundance data were matched to ROSMAP subjects with available SenAD scores using participant identifiers. Associations between metabolite abundances and SenAD scores were evaluated using Spearman rank correlation, with Benjamini–Hochberg false discovery rate correction applied within the corresponding metabolite groups. Metabolite abundances were Z-score standardized for heatmap visualization.

### Human-to-Mouse Ortholog Mapping

Mouse Ensembl gene identifiers were mapped to mouse Entrez Gene IDs and gene symbols using the mapIds function from the AnnotationDbi R package with the org.Mm.eg.db annotation database. Mouse-to-human ortholog mapping was subsequently performed using the homologene R package, with mouse (*Mus musculus*, NCBI taxonomy ID: 10090) as the input species and human (*Homo sapiens*, NCBI taxonomy ID: 9606) as the target species. When multiple mappings were returned for the same mouse Entrez Gene ID, the first mapping was retained to obtain a unique mouse-to-human mapping. The resulting ortholog annotations were merged with the original mouse gene annotation table, retaining mouse genes without an identified human ortholog as missing mappings. These mappings were used to align mouse gene expression data with the human-derived SenAD model features for cross-species analyses.

### Mouse Pathway Enrichment Scoring

Pathway enrichment scores in mouse bulk RNA-seq data were calculated using single-sample Gene Set Enrichment Analysis (ssGSEA), based on the gene-set enrichment framework described by Subramanian et al. ^39^, and implemented in the GSVA R package. Curated gene sets were obtained from Gene Ontology (GO), Reactome, and other pathway databases. Human and mouse genes were matched using their corresponding Entrez Gene IDs. ssGSEA was applied to normalized gene expression matrices to calculate pathway enrichment scores for each individual mouse sample. Associations between pathway enrichment scores and SenAD scores were evaluated using linear regression, with the coefficient of determination (R²) and corresponding P values reported. Pathway enrichment scores were also compared between experimental groups to characterize changes associated with AD pathology and cPLA2 inhibitor treatment.

### Mouse Bulk RNA-seq Datasets and Differential Expression Analysis

Previously published mouse bulk RNA-seq datasets were obtained from the Gene Expression Omnibus (GEO; accession GSE168137) and the AD Knowledge Portal (Synapse ID: syn26943950). These datasets included 5xFAD mice, 5xFAD mice carrying the Trem2 R47H variant (MODEL-AD, GSE168137, syn26943950), and corresponding control animals. Gene expression data were analyzed using the bulk-translated SenAD model to evaluate disease-associated transcriptional changes across genotypes, brain regions, and ages.

Differential gene expression analysis between 5xFAD and wild-type (WT) mice was performed using DESeq2 in R. Gene-level log2 fold changes were estimated from the negative binomial model implemented in DESeq2. Differential expression results were integrated with the corresponding coefficients from the bulk SenAD model to assess the contribution of individual genes to the disease-associated SenAD signal. For each gene, the log2 fold change between 5xFAD and WT mice was multiplied by its corresponding SenAD model coefficient to generate a coefficient-weighted expression change. These values were used to identify genes whose disease-associated expression changes contributed positively or negatively to the SenAD score.

### Mouse models and BRI-50460 treatment

All animal experiments were approved by the Institutional Animal Care and Use Committee of the University of Southern California. Animals were maintained in a pathogen-free facility at the University of Southern California under a standard 12-hour light/dark cycle, with ad libitum access to water and chow diet. Every effort was made to minimize animal stress and reduce the number of animals used. APOE4/5xFAD (E4FAD) were treated with BRI-50460 for 8 weeks (oral gavage, 10mg/kg body weight, one dosage per day) starting at 7-month-old. After treatment, mice were euthanized using isoflurane and perfused with cold PBS, and brains were collected for biochemical and histopathological analyses.

For the pharmacological intervention experiments, 5-8 female mice per treatment group were included, depending on the assay. Cortical tissues were collected for bulk RNA sequencing, 4-hydroxynonenal (4-HNE) immunofluorescence, and Western blot analyses. The animals used for these assays were partially overlapping but were not identical across all measurements. Each mouse was considered an independent biological replicate, and statistical analyses were performed using the available biological replicates for each assay. Assay-specific sample sizes are indicated in the corresponding figures.

### Mouse RNA Sequencing and Differential Expression Analysis

For mouse brain bulk RNA sequencing, tissue processing and RNA isolation were performed with the addition of RNase inhibitor (MedChemExpress, HY-K1033) at each step. Total RNA was purified using an RNA purification kit (Qiagen, 74134). RNA quantification, library preparation, and sequencing were performed by Novogene.

Raw sequencing reads were assessed for quality using FastQC. Transcript abundances were quantified using Salmon in quasi-mapping mode against the GRCm39 mouse reference transcriptome, with bias correction enabled, and aggregated to gene-level counts using tximport. Differential gene expression analysis between BRI-50460-treated and vehicle-treated E4FAD mice was performed using DESeq2, with size-factor normalization and negative binomial modeling. Differential expression significance was assessed using the Wald test, with Benjamini–Hochberg correction for multiple testing. Genes with an adjusted *P* < 0.05 were considered differentially expressed.

Treatment-associated gene expression changes were integrated with the bulk-translated SenAD model by multiplying each gene’s DESeq2-derived log2 fold change by its corresponding SenAD model coefficient. Positive coefficient-weighted values indicate expression changes predicted to increase the SenAD score, whereas negative values indicate changes predicted to decrease the score.

### Immunofluorescence (IF) staining of 4-HNE on mouse brain slides

The frozen slides were equilibrated for 30 min at room temperature and rinsed twice with 0.025% Triton X-100 in Tris-buffered saline (TBS). After blocking with a buffer containing 5% goat serum, 1% BSA and 0.025% Triton X-100 in TBS for 1 h at RT, the sections were incubated overnight with 4-HNE antibody (Alpha Diagnostic Intl. Inc, HNE11-S, 1:500) diluted in TBS containing 1% BSA and 0.3% Triton X-100 at 4 °C. After washing with TBS containing 0.025% Triton X-100, the Alexa Fluor 647-conjugated anti-rabbit antibody ( Thermo Fisher, A-21245, 1:200) were applied to the slides for 1 h at RT preventing light. After washing, the slides were mounted using a mounting medium containing DAPI (Sigma F6057). Images were acquired using Zeiss Axio Observer 7 equipped with a 20x objective and 4-HNE mean intensity was quantified using intensity measurements in ImageJ with a fixed threshold. Slides were identified by coded numbers to maintain blinding to the experimental group and genotype during image acquisition and analysis.

### Western blot

Mouse cerebral cortex was lysed in TBS buffer supplemented with protease and phosphatase inhibitors, followed by centrifugation at 15, 000 × g at 4 °C for 60 min. The supernatant was collected, and protein concentration was determined using a bicinchoninic acid (BCA) assay kit. Protein samples were separated by 10% SDS-polyacrylamide gel electrophoresis (SDS-PAGE) under reducing conditions and transferred onto nitrocellulose membranes (Bio-Rad, 1704270). Membranes were blocked with 5% nonfat dry milk (Bio-Rad, 1706404) in Tris-buffered saline containing 0.5% Tween-20 (TBST) for 1 h at room temperature, followed by overnight incubation with primary antibody diluted in 5 % BSA at 4 °C. After washing, membranes were incubated with horseradish peroxidase (HRP)-conjugated secondary antibodies for 1 h at RT. A chemiluminescent HRP substrate (Millipore, WBKLS0500) was used for signal detection. Chemiluminescent signals were captured using an X-ray film, and band intensities were quantified by densitometry using Gel Quant NET software.

The following primary antibodies were used: 4-HNE antibody (Alpha Diagnostic Intl. Inc, HNE11-S, 1:500), p-cPLA2 (1:1000, Cell Signaling Technology #53044), cPLA2 (1:400, Santa Cruz Biotechnology sc-376618), Phospho-p38 (1:1000, Cell Signaling Technology #4511S), p38 (1:1000, Cell Signaling Technology #9212S), Phospho-ERK1/2 (1:1000, Cell Signaling Technology #4370S), ERK1/2 (1:1000, Cell Signaling Technology #4695S), Phospho-JNK (1:1000, Cell Signaling Technology #9255S), JNK (1:1000, Cell Signaling Technology #9252S).

### Quantification and Statistical Analysis

Statistical analyses were performed using R and Python. Unless otherwise specified, comparisons between two independent groups were conducted using two-sided Wilcoxon rank-sum tests, with individual human subjects or mice serving as independent biological replicates. For comparisons involving multiple diagnostic groups, genotypes, or experimental conditions, pairwise comparisons were performed against the designated reference group, as indicated in the corresponding figures. For spatial transcriptomic analyses, spot-level SenAD scores were averaged within each subject or mouse and anatomical region before statistical testing to avoid treating multiple spots from the same biological sample as independent observations.

Associations between SenAD scores and human brain metabolites, phospholipids, and oxylipins were assessed using two-sided Spearman rank correlations. Multiple-testing correction was performed using the Benjamini–Hochberg false discovery rate (FDR) procedure within the corresponding metabolite or lipid groups. Correlation coefficients (ρ), nominal *P* values, and FDR-adjusted significance are reported where applicable. Associations between SenAD scores, gene expression, and pathway enrichment scores in mouse datasets were evaluated using linear regression, with coefficients of determination (R²) and corresponding *P* values reported. Analyses pooling animals across genotypes and ages were performed as specified in the figure legends.

For single-nucleus transcriptomic analyses of canonical senescence signatures, statistical comparisons were performed using the regression models described in the corresponding figure legends, including zero-inflated beta regression and linear mixed-effects models where applicable. Machine learning performance was assessed using five-fold cross-validation and held-out evaluation datasets, with discrimination quantified using the area under the receiver operating characteristic curve (AUC). The independent SEA-AD cohort was used for external model evaluation.

Differential gene expression analysis of mouse bulk RNA-seq data was performed using DESeq2 with negative binomial generalized linear models. Statistical significance was assessed using Wald tests, and *P* values were adjusted for multiple testing using the Benjamini–Hochberg procedure. Genes with adjusted *P* < 0.05 were considered differentially expressed. Pathway enrichment scores were calculated using single-sample gene set enrichment analysis (ssGSEA), and differences between experimental groups were evaluated using the statistical approaches specified above.

For pharmacological intervention experiments, 5-8 mice per treatment group were included depending on the assay. RNA sequencing, immunofluorescence, and Western blot analyses were performed on partially overlapping sets of animals. Individual mice served as biological replicates, and technical measurements from the same animal were summarized at the mouse level before statistical comparisons.

Unless otherwise indicated, statistical significance was defined as *P* < 0.05. Significance levels are indicated as ns, not significant; *P < 0.05 (*), P < 0.01 (**), P < 0.001 (***), and P < 0.0001 (****)*. Sample sizes, statistical tests, and multiple-testing corrections are provided in the corresponding figure legends.

